# New mechanistic insights into stomatal functioning from microstructure and microrheological analysis

**DOI:** 10.64898/2026.12.15.774450

**Authors:** Raghav Sahai Mathur, Saveri Puchalapalli, Snigdhadev Chakraborthy, Basudev Roy, Susy Varughese

## Abstract

Guard cells control stomatal opening and closing and thus help plants adapt to changing levels of humidity and carbon dioxide in the environment. Despite being studied extensively, measurement of the mechanical properties of the guard cell and its components is sparse except for the turgor pressure. Hence, to understand the contributions of various guard cell components including the guard cell fluid, it is necessary to use novel experimental approaches. In-vivo, non-destructive microrheology experiments were conducted for the first time on itTradescantia zebrina guard cells using chloroplasts found within the guard cells as optical traps. Viscoelastic properties obtained from the power spectral density (PSD) data were fitted using Stokes-Oldroyd-B viscoelasticity model. Guard cell fluids show distinct viscoelastic responses in the closed and open states. Changes in the viscosity of the guard cell fluid as well as guard cell wall stiffness are reported. Optical microscopy images of the guard cells were analysed using image analysis tools to understand guard cell wall mechanical property changes during stomata closing. Stiffness variation of the guard cell walls estimated from the morphology changes of the stomata shows a clear biphasic nature with a slow and fast phase.

Guard cell fluid; microrehology, microscopy; stomata; modulus of guard cell wall, viscoelasticity; chloroplast optical trap; biphasic modulii

## 1 Introduction

The stomata are microscopic pores located in the leaf epidermis [1] that regulate the diffusion of gases for photosynthesis and respiration, as well as control water loss via transpiration [2, 3, 4, 5]. Specialised cells called guard cells control stomatal aperture in response to variations in atmospheric vapour pressure deficit (VPD) [6, 7, 8], temperature [9], CO_2_ concentration [10], and light [11]. Understanding the mechanics of guard cells that enable them to sense and respond to environmental factors could help develop more sensitive and robust sensors and actuators, with applications in weather prediction to reduce global warming.

The environmental stimuli to close the stomata cause the efflux of potassium (K^+^) ions, chloride (Cl^-^) ions and malate from their respective ion channels located in the guard cell plasma membrane and vacuolar membrane (tonoplast) [12, 13, 14]. This creates an osmotic gradient, leading to water efflux and a subsequent loss of turgor pressure from within the guard cells [13, 15]. Variations in the turgor pressure have been experimentally measured using a pressure probe setup in *Vicia faba*, *Trandescantia virginiana*, *Ginkgo biloba* and *Nephrolepis exaltata*, and it was observed to vary from 3.0-5.0 MPa in the open state to 0.3-1 MPa in the closed state [16, 17, 18, 19]. This decrease in pressure also results in a 20-40% volume reduction of the guard cells [20, 21]. The volume of the guard cells in *V. faba* was measured using light microscopy and a curved cylinder approximation, and followed a sigmoidal relationship with turgor pressure [17]. A similar sigmoidal relationship was also shown between guard cell aperture and the hydrostatic pressure in *T. virginiana* by considering aperture to be proportional to guard cell volume [18, 19]. However, this pressure-aperture relationship followed a convex relationship for *G. biloba* and *N. exaltata* [16]. This contrasting behaviour observed between the two pairs of species has been attributed to differences in their chemical composition and mechanical properties. The guard cells of gymnosperms (*G. biloba*) and ferns (*N. exaltata*) contain abundant lignin, which is rare in the guard cells of angiosperms (*V. faba*, *T. virginiana*), which are mainly composed of pectin and cellulose [16]. Lignin makes the guard cell wall more resistant to deformation than the cellulose-rich walls of angiosperms, resulting in a smaller range of motion [16]. Further, the changing elastic properties of the cell wall during inflation in angiosperms may be contributing to their sigmoidal behaviour[16].

Measuring the elastic and mechanical properties experimentally is challenging because invasive techniques often compromise cell integrity and alter the properties themselves, leading to inaccurate readings [22, 23]. Previous studies used simple mechanical relationships and modelling approaches, in combination with imaging techniques, to explain guard cell mechanics. The turgor pressure measurements for (*V. faba* were plotted against volume, measured using a confocal microscope, and fitted using a power law function in [17]. The elastic modulus (*ɛ* = *V_g_dP_g_/dV_g_*) of the guard cells was determined by differentiating the power law function and plotted against turgor pressure [17]. It showed a monotonic increase, suggesting that as the pore opened, the resistance to expand further increased. This changing elastic modulus results in two regimes of guard cell opening — isotropic expansion and anisotropic expansion [17, 24]. During isotropic expansion at low pressure, the cellulose microfibrils are loosely embedded in the guard cell wall matrix, resulting in roughly equal stretching of the cell wall along the radial and tangential directions [17, 24]. In contrast, as the guard cell expands further, the fibrils orient along the radial direction, become taut, and restrict radial movement, thereby leading to anisotropic elongation along the longitudinal direction [17, 24].

Pectin, a polysaccharide commonly found in plant cell walls, has also been experimentally shown to be necessary for proper stomatal functioning by providing flexibility to the cell walls and ensuring wall integrity [25, 26]. Immunolabeling in combination with fluorescence microscopy or transmission electron microscopy shows that it is unevenly distributed within the cell walls, with a higher concentration at the poles [27, 28]. This spatial distribution of pectin coincides with the higher stiffness detected at the poles using atomic force microscopy experiments, which resists the elongation of stomata along the longitudinal direction after a certain point [29, 30, 28]. Finite element modelling (FEM) confirmed that polar stiffening redirects the force generated due to turgor pressure to increase the pore aperture more efficiently, while also improving the response sensitivity of aperture movements [29]. FEM was also used to understand the crucial role of mechanical anisotropy, originating from the radial arrangement of cellulose microfibrils, in the guard cell opening process [31].

Computational models of the guard cells have been developed to further understand the role of cell walls in stomatal dynamics. The biomechanical model of a three-dimensional guard cell pair validated the crucial role of circumferentially-oriented cellulose microfibrils in imparting anisotropy to the guard cell wall [32]. This anisotropy proved necessary in their simulations for the pore aperture to open as turgor pressure increased. Additionally, they used optimisation techniques to infer the elastic modulus of the cellulose microfibrils, which was found to be orders of magnitude larger than the elastic modulus of the surrounding guard cell wall matrix [32]. This high microfibril modulus provided the necessary rigidity to prevent elongation along the radial direction as observed during guard cell opening experiments. To explain the non-linear relationship between pore aperture and turgor pressure, the authors suggest that the cell wall matrix undergoes a strain-stiffening as turgor pressure increases [32]. When guard cell opening was simulated using the above relationship, the pressure-aperture profile matched the one given by pressure probe experiments [16, 17], indicating an increase in the matrix modulus by almost 12 times compared to the undeformed state [32]. A similar prediction, that the guard cell walls must possess an appropriate stiffness to match the observed turgor pressure range, was obtained using a systems dynamics modelling approach, which also suggested the viscoelastic nature of the cell wall as being important for proper functioning [33].

A majority of the earlier studies were focused on the mechanics and the structure of the guard cell wall, and the role it plays in the guard cell dynamics. The role of turgor pressure is also used to explain the mechanics of stomatal opening and closing. However, experimentally measuring the the guard cell fluid properties, such as viscosity has been difficult due to the destructive nature of in-vitro experiments. Most of the mechanical models used for the study of guard cell mechanics also do not incorporate any guard cell fluid properties other than turgor pressure. In this work, we show that microrheology techniques using optical tweezers can be used to measure the viscosity changes within the guard cells as a function of stomatal aperture variation. Although microrheology using optical tweezers is used to understand the viscoelastic properties of various biological systems, especially in vitro, it has not been explored to investigate plant cell mechanics. In the present study, we explore the use of chloroplasts within the guard cells as optical traps to investigate the viscoelastic properties of the guard cell fluid for the first time. We also use optical microscopy image analysis to understand the dimensional changes in the guard cell to support the stomatal mechanics. These experiments show that microrheology using optical traps can give deeper insights into the guard cell mechanical properties.

## 2 Materials and Methods

### 2.1 Sample collection

The *Tradescantia zebrina* plant species was selected for this study due to its natural purple pigmentation on the underside of leaves and its abundance of stomata, which makes observation of stomata straightforward [34]. It is abundantly present, easy to grow and requires minimal care. *Tradescantia zebrina* responds visibly to changes in environmental conditions and does not require excessive preparation for observing under the microscope, making it ideal for stomatal studies [35].

The *Tradescantia zebrina* plant growing outdoors in the tropical climate of Chennai, Tamil Nadu, with high humidity all year round, was replanted in a more portable pot by cutting a few stems and inserting them in well-watered soil for ease of experimentation. Normal plant growth resumed approximately 3–4 weeks after replanting the stem cuttings, indicating that the plants had overcome the initial stress associated with wounding. To determine when the stomata were most open, they were observed under the microscope at different times of the day from February to March when the ambient temperature ranged from 22 °C to 34 °C. The leaves that were observed were nearly fully grown and taken from near the tip of the stem. It was observed that the stomata were most open in the morning between 9 am-11 am, at a temperature of around 27 °C and relative humidity of about 84%, which is when the microrheology experiments were conducted.

**Figure 1:**
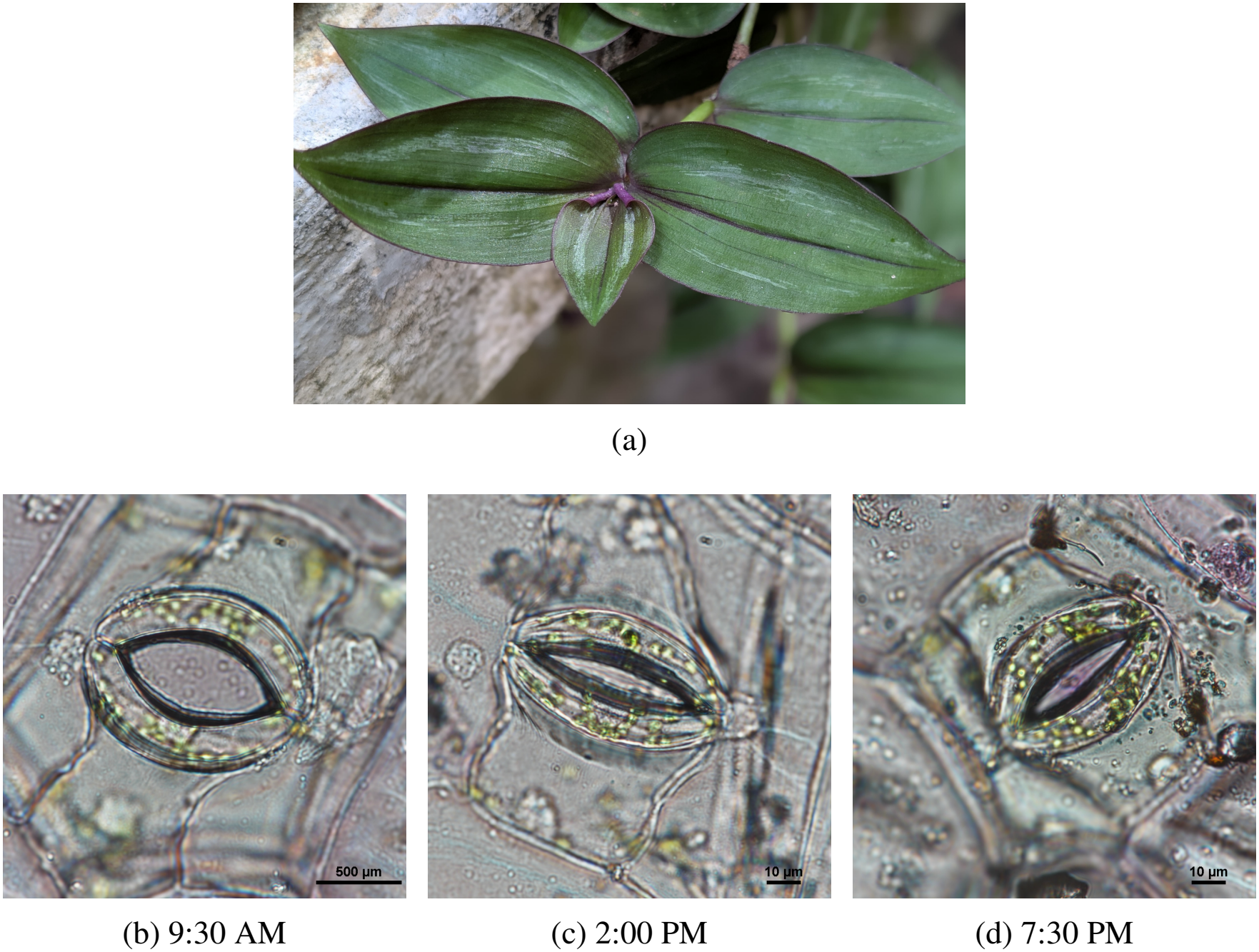
(a) Leaf sample of *T. zerbina* used for the study. Stomatal aperture observed in the month of February at (b) 9:30 am, (c) 2:00 pm, (d) 7:30 pm.

### 2.2 Morphology of the guard cells from optical microscopy

To study the morphological changes in the guard cell of stomata, leaf samples of *Tradescantia zebrina* were observed under the microscope between 10 am-1 pm at a temperature of about 27 °C. The leaves were cleaned using de-ionised water (Millipore). A small piece of the leaf epidermal layer near the tip was torn carefully from near the tip and placed on the glass slide, lit from above. The closing of the stomata was observed under the microscope at 100x magnification using a Nikon - LV 100 ND optical microscope. Images were taken at two-minute intervals until there was no significant change in stomatal aperture. Eight stomatal dimensions/parameters such as, length of outer guard cell major and minor axes, length of pore major and minor axes, the guard cell lumen radius, *ρ*, the curvature guard cell length, *h* (schematic shown in Figure 2), the outer guard cell area and the pore area, were estimated using the ImageJ software. The guard cell lumen radius *ρ* and curvature *h* were used to estimate the volume of the guard cell, assuming a curved cylinder approximation of the guard cell shape. A large number of leaf samples were analysed to get proper closing data for the stomata. From this data, 5 data sets were considered for morphological analysis of the stomata. Error in the estimation of the dimensions is shown using error bars in the respective figures.

**Figure 2:**
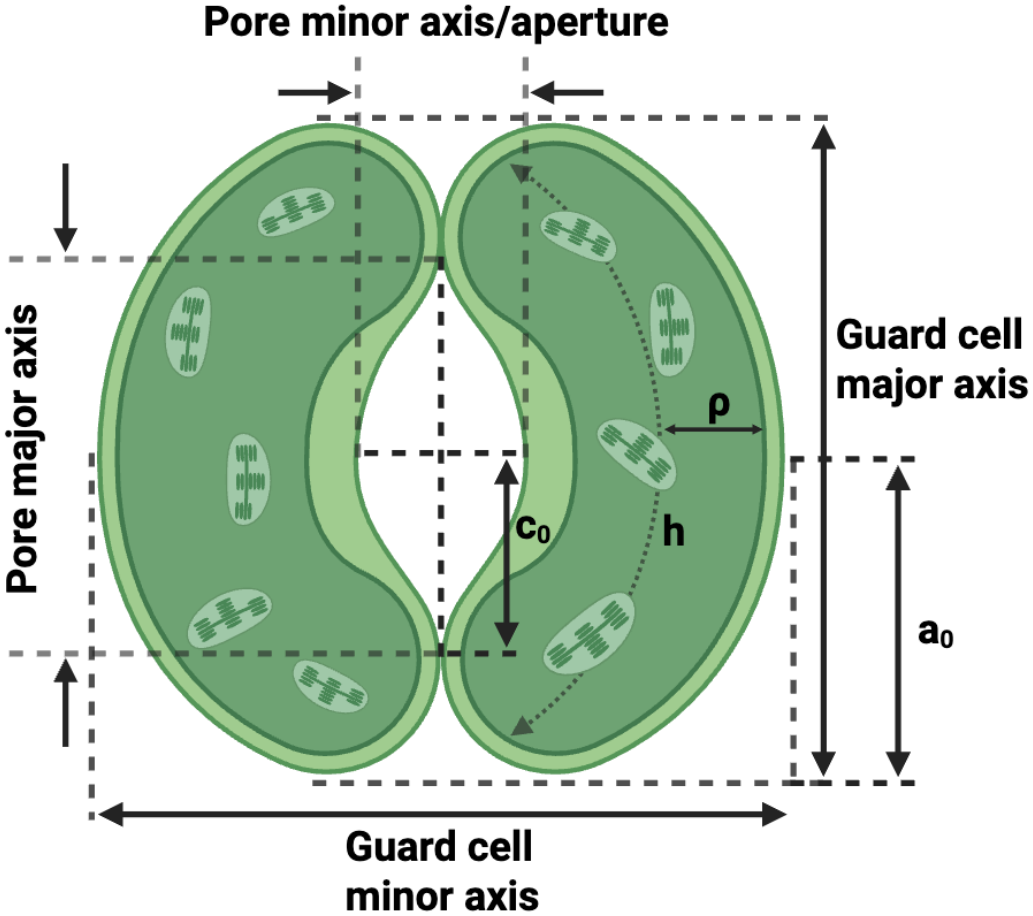
Schematic of the stomata showing all the measured dimensions. Notations are adapted from [***<*empty citation*>***].

### 2.3 Estimation of guard cell mechanical properties

Assuming the guard cell as a curved cylinder, we estimate the flexural modulus (*E_f_*) and strain (*ɛ*) of the guard cell wall from the dimensional variations observed in optical microscopy images obtained at various intervals of time during the closing of the stomata. These dimensions were also used to estimate the stomatal force (*F_g_*) acting on the guard cell. The thickness of the guard cell wall is taken to be uniform along the entire guard cell geometry.

#### 2.3.1 Estimation of turgor pressure

Turgor pressure (*P_g_*) information is required for estimating the stomatal force (*F_g_*) and the flexural modulus (*E_f_*) of the guard cell. However, since we could not measure the turgor pressure within the guard cells of *T. zebrina* used in the present study, we used the pore aperture vs. turgor pressure data obtained experimentally for *T. virginiana* [18]. Both, *T. zebrina* and *T. virginiana* thrives in moderate temperatures ranging from 13 °C to 27 °C [36], with high humidity resulting in a large stomatal size in both the species [37]. The stomata size for *T. virginiana* varies between 68-79 *µm* [38, 37], whereas for *T. zebrina*, it ranges from 60-65 *µm*. The aperture vs. pressure data was modelled using a sigmoid function equation (1) [24] which was used to obtain the turgor pressure values for the measured pore minor axis/aperture for *T. zebrina* (Supporting information, Figure S2).

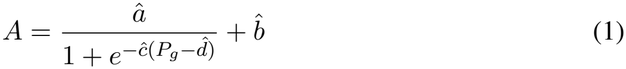

where, *A* is the pore aperture, *â*, *b̂*, *ĉ* and *d̂* are the fitted parameters (Supporting information, Figure S2.).

#### 2.3.2 Estimation of the strain and flexural modulus of the guard cells

The strains *ε_major_* and *ε_minor_* along the major and minor axes of the guard cells during the stomatal closing process were estimated using image analysis obtained from the optical microscopy. The strain is defined as,

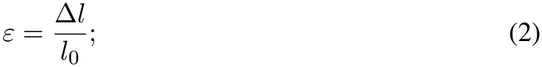

where *l*_0_ is the initial length of the axis in the open state and *l* is the length of the axis at any time, t. The flexural modulus, *E_f_* of the guard cells is obtained by considering the individual guard cell as a simply supported circular beam undergoing three-point bending (Figure 3);

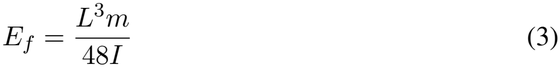

**Figure 3:**
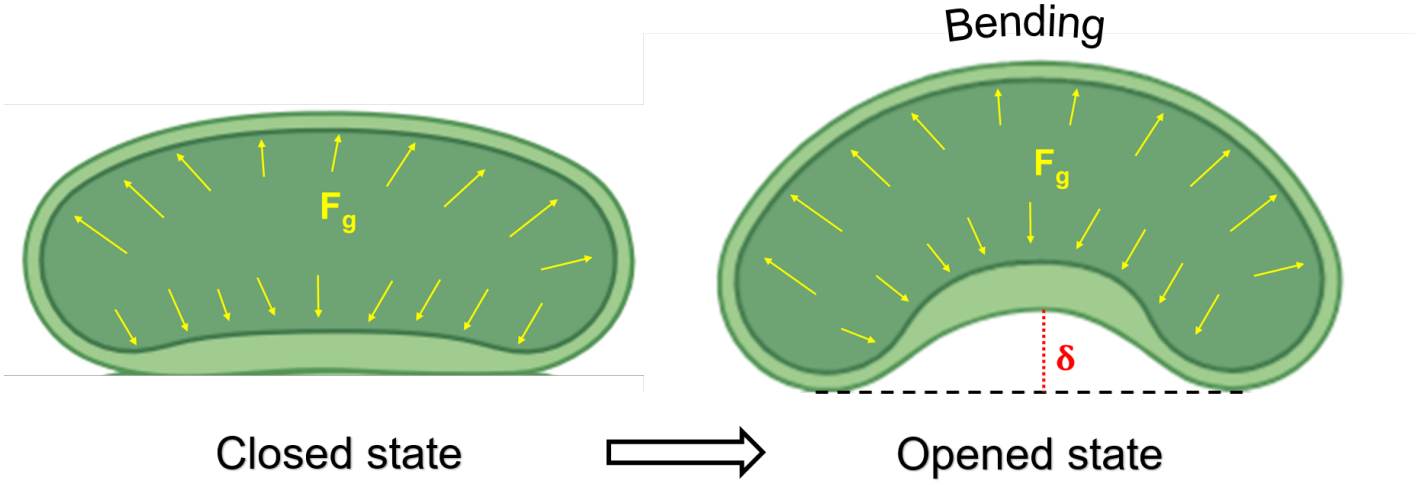
Schematic showing bending of the single guard cell during the opening process

where *L* is the length of the beam (length of outer major axis), *m* is the slope obtained from the stomatal force (*F_g_*) vs. deflection (*δ*). In the case of the stomatal opening-closing process, the deflection (*δ*) is taken as half of the aperture length (*δ* = *A/*2) and *I*, the second moment of Inertia for a circular cross section is given by

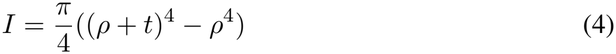

where *t* is the guard cell wall thickness, which is found to be 3.9 *µ*m from the optical microscopy images, and *ρ* is the guard cell radius.

#### 2.3.3 Estimation of stomatal forces

The force *F_g_* generated by the guard cell turgor pressure *P_g_* is given by the equation [39].

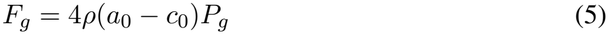

where *ρ* is the radius of the guard cell lumen measured from the microscopy data for each time step (shown in Figure 2). The *a*_0_ and *c*_0_ are the half lengths of the outer guard cell and the pore major axes, respectively (shown in Figure 2), measured in the closed state. *P_g_* is the turgor pressure inside the guard cells. The obtained stomatal force vs. time data were fitted using an exponential decay function of the following form:

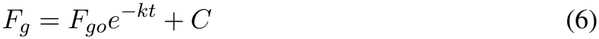

where, *F_go_* is the initial force, *k* is the decay constant and *C* is the force at minimum aperture length. Fitting was performed in Python using the curve_fit function from scipy.optimize package. Fit quality was assessed using the coefficient of determination (*R*^2^) and adjusted *R*^2^, and model comparison was carried out using an F-test to evaluate the significance of including the offset term *C*. The stomatal force data were fit using two straight line equations with slope *m* and y-intercept *c* as the parameters. The first line (fast phase) was fit to the data from 0 to 12 min, and the second line (slow phase) was fit from 14 to 22 min. The quality of the fits was assessed using the Pearson correlation coefficient (PCC).

### 2.4 Viscosity measurement within the guard cells - Microrheology

Optical tweezers were used to determine the viscosity of the fluid within the guard cells. Optical tweezers work based on the principle of conservation of momentum and balance of optical forces and are used to study the mechanical properties of a material by using a focused laser beam to trap a bead present within the system. The bead should have a refractive index greater than that of the surrounding medium to be able to trap successfully [40]. The bead size determines the trap stiffness *k_trap_* of the optical tweezer. The trap stiffness is analogous to the spring constant and determines the resistance to displacement *x* of a particle to the applied force (equation 7). A higher trap stiffness increases the force resolution of the measurement.

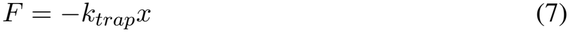

To measure the viscosity of the fluid within the guard cells, a leaf epidermal layer was carefully peeled off from a *Tradescantia zebrina* plant, placed on a glass slide, and covered with immersion oil. Since the viscosity inside the guard cells needs to be measured without puncturing the guard cells, incorporating passive colloidal beads as a trap is difficult in this system. However, we found the chloroplasts, which are naturally present inside the guard cells, function as effective optical traps in this case. The diameter of the chloroplasts typically ranges from 3 to 5 *µm* and are spherical in shape. The suitable refractive index of the chloroplasts makes them effective for optical trapping [41, 42, 43] (corresponding images and video are shown in Supporting information, Figure S4, Video S1.). Near-infrared laser with a power of 100 mW and a wavelength of 975 nm was used since it is known to reduce photodamage in biological samples [44]. The room was maintained at a temperature of 25 °C during the course of the experiment. Data collection was performed between 09:30 and 12:00, from March 27 to April 4, to ensure consistency in ambient light and temperature conditions.

The optical tweezer setup is shown in the Figure 4. The OTKB/M Optical Tweezers kit from Thorlabs, USA, was used to perform the experiment. The particles (chloroplasts) were trapped using an oil immersion objective of 100X, 1.3 NA from Olympus with an inverted microscope configuration. A condenser lens (E Plan 4×, NA 0.13, air-immersion, Nikon) was used to collect forward-scattered light. A TEM_00_ mode laser (RGB Laser Systems) with a wavelength of 975 nm is used for simultaneous trapping and detection of the microparticle. The forward scattered light is then reflected by a dichroic mirror (DM-2) and directed to a quadrant photodiode (QPD) to detect the translational motion of the trapped particle. As the trapped bead undergoes Brownian motion, it experiences a restoring force due to the optical trap, which behaves like a harmonic potential [40, 44]. Computing the Fourier transform of the time series data of the position of the bead gives its power spectral density (PSD), which indicates how much the trapped bead fluctuates at different frequencies. Trapped particles typically exhibit larger positional fluctuations at lower frequencies and smaller fluctuations at higher frequencies, reflecting the viscous damping and restoring force of the optical trap [40]. At lower frequencies, typically less than 5 Hz, PSD is dominated by 1/f noise or pink noise, which is characterized by an inverse proportionality between power and frequency [45]. The PSD corresponding to the x-axis was plotted against the laser frequency on a log-log scale. The PSD data could be fitted reasonably well using the Stokes Oldroyd-B model (equation 8), which is used to study the viscoelastic properties of the medium. [46]. According to this model, the PSD of the optically trapped chloroplast is given as,

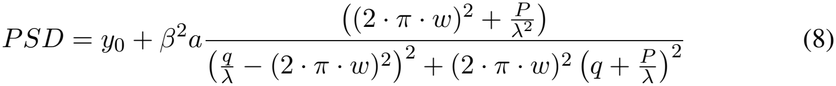

where, *a* is the amplitude (*Volts*^2^*/Hz*), *β* is the calibration factor, 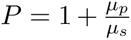 where, *µ_s_* is the zero frequency solvent viscosity and *µ_p_* is the zero frequency fluid viscosity, 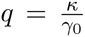 where, *κ* is the trap stiffness and *γ*_0_ is the drag coefficient for the solvent, *ω* is the frequency, and *λ* is the fluid relaxation time. The constant *y*_0_ is added to the PSD to account for the system noise floor. The solvent is assumed to be water present in the guard cell, thus *µ_s_* is considered to be 1 mPa.s for the analysis.

**Figure 4:**
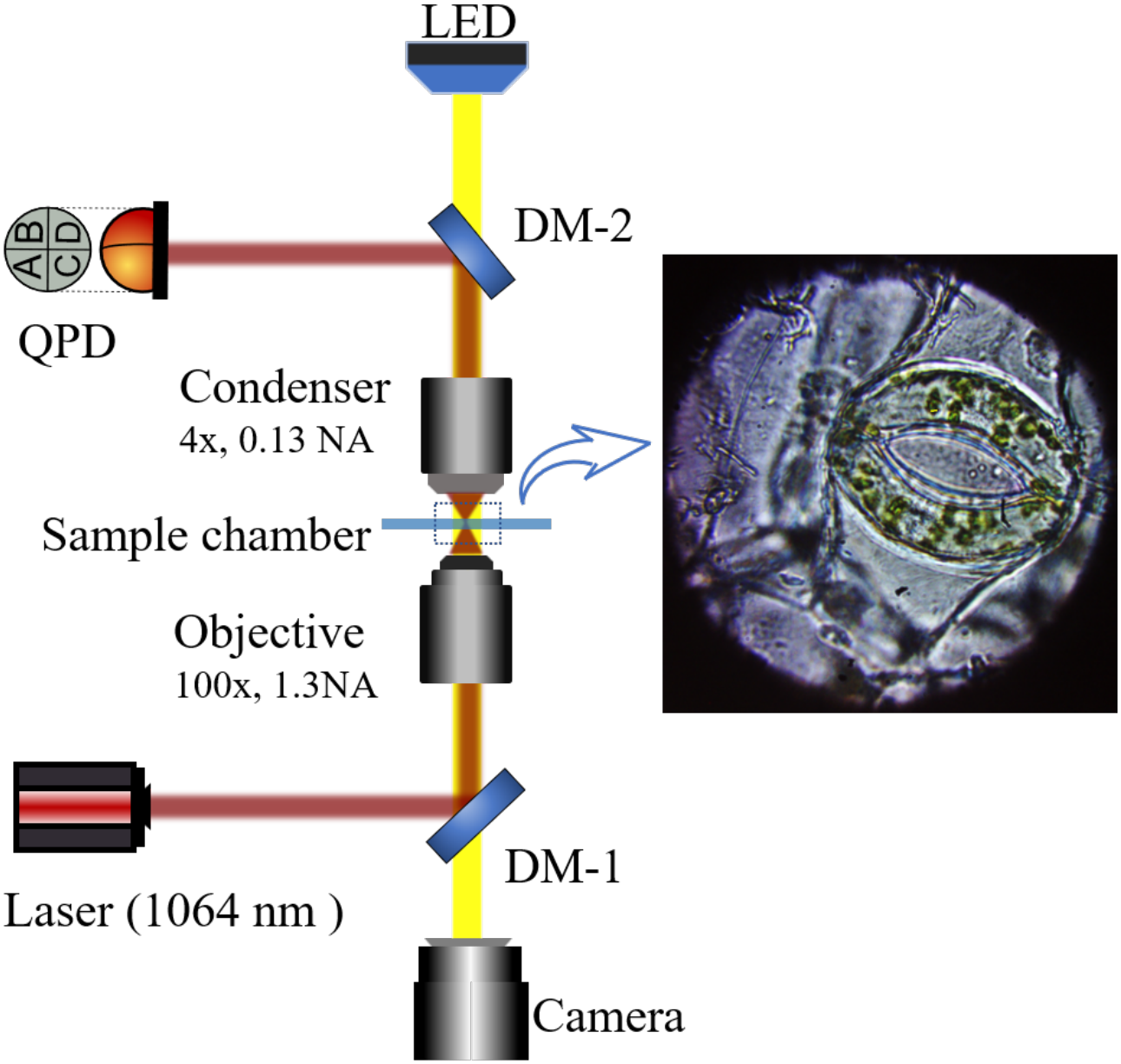
Optical tweezer setup used for chloroplast trapping.

*P*, *q*, *a* and *λ* values are obtained from the fitting of the data using equation 8. The parameters *q* depend on the laser power and the refractive index of the probe particle. Since the laser power was kept constant throughout the experiment, *q* can be considered constant. The PSD data is used for model fitting after cleaning the spurious peaks, which were present due to electrical noise from the power supply and environmental vibrations. The low-frequency region, up to 10 Hz was also ignored during fitting, as the Oldroyd-B model fails to capture active motion behaviour in the low-frequency domain. Similarly, the data in the high-frequency region beyond 1000 Hz was also not considered. The PSD data from 10 to 1000 Hz was only considered for data fitting.

Preliminary viscosity measurements of the guard cell fluid using optical traps indicated a viscoelastic nature of the fluid. Hence, for further analysis, the complex viscosity (*µ^∗^*(*w*)) of the guard cell fluid is taken into account as follows [47]:

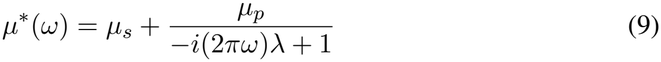

From the frequency-dependent complex viscosity, the real part indicating storage modulus (*G′*(*ω*)) and the imaginary part indicating loss modulus (*G″*(*ω*)) of the complex shear modulus (*G^∗^*) were obtained as,

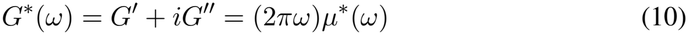

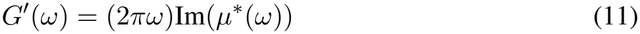

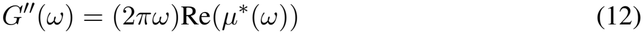

where *ω* is the angular frequency in rad/s. The storage modulus represents the elasticity of the fluid whereas, the loss modulus reflects the fluid-like (viscous) or energy-dissipating part of the viscoelastic fluid. The fluid is said to be more viscoelastic solid-like when *G′*(*ω*) *> G″*(*ω*) and vice-versa. The crossover of *G′*(*ω*) and *G″*(*ω*) indicates transitions from fluid-like to solid-like or vice-versa and is used widely for describing viscoelastic fluids/gels.

## 3 Results

To understand the mechanics of the stomatal opening-closing process, we use the morphology changes of the guard cells and the fluid behaviour inside the guard cells. Optical microscopy images obtained during the closing process of *T. Zebrina* plant stomata are used to estimate the stomatal pore dimensional changes and the mechanical properties of the guard cell wall. Microrheological measurements were conducted *in vitro* using chloroplasts as optical traps within the guard cell to understand viscosity changes during the stomatal opening-closing process. We use an innovative approach of trapping the chloroplasts to do these measurements with minimal or no disturbance of the guard cell functioning (Supporting information, Video S1). Viscosity changes within the guard cell, and mechanical properties, such as modulus and strain changes of the guard cell wall, are used to understand the mechanism of stomatal opening.

### 3.1 Variations in stomatal dimensions during closing

Changes in guard cell dimensions during the closing of the stomata are shown in Figure 5 a-f as observed under the optical microscope. It takes approximately 20 min for the stomatal pore to reach its minimum area from its fully open state, after which the changes are negligible. Eight dimensions of the stomata shown in Figure 2 were determined from the optical microscopy images using ImageJ software and is shown in Figure 6a-g. The length of the guard cell major axis remains nearly constant throughout the closing process (Figure 6a), indicating that the poles of the guard cells are being held in place during closing/opening processes due to polar stiffening [28]. The guard cell minor axis displays a gradual decline in length over time (Figure 6b) and reaches a minimum value of about 35 *µm*. The decrease in the pore major axis is less than 5 *µm* (Figure 6d). It becomes nearly constant after 14 min. The pore minor axis shows a continuous decrease, reaching a minimum value of about 4.3 *µm* (Figure 6e). The rate of the stomatal pore closing process indicates two regimes, as shown in Figure 6e. The rate of decrease in the minor axis length is fast until 12 min, after which it slows down (Figure 6e). The pore area decreases monotonically and reaches a minimum value of about 110 *µm*^2^ (Figure 6f). Pore closing along the minor axis direction seems to be the main driver of stomatal closure, as it has a similar trend to the pore area. The outer guard cell area decreases until 10 min and then remains nearly constant (Figure 6c) at around 2000 *µm*^2^.

**Figure 5:**
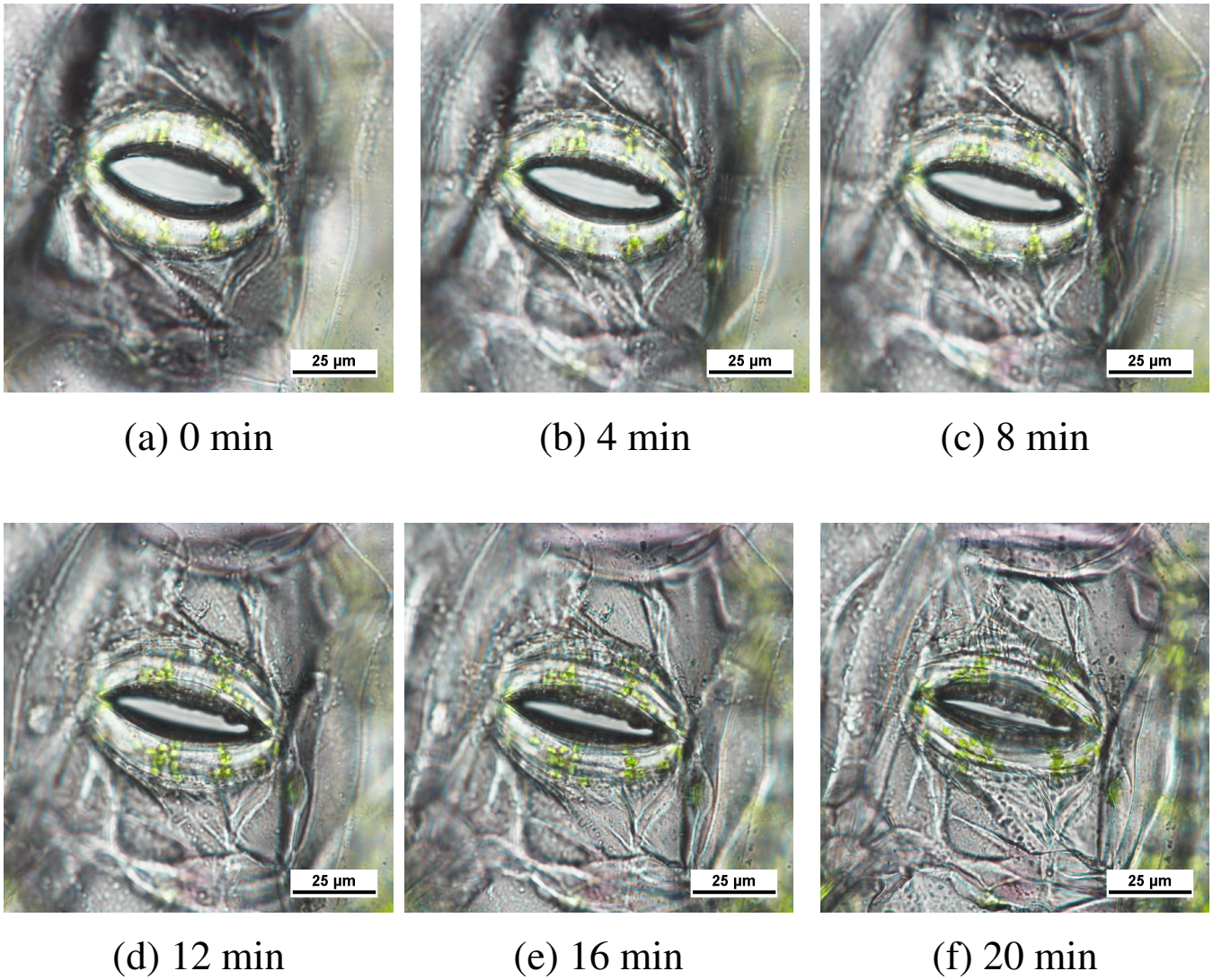
Optical microscopy images showing changes in stomatal pore shape during the closing process of *T. Zebrina* leaf

**Figure 6:**
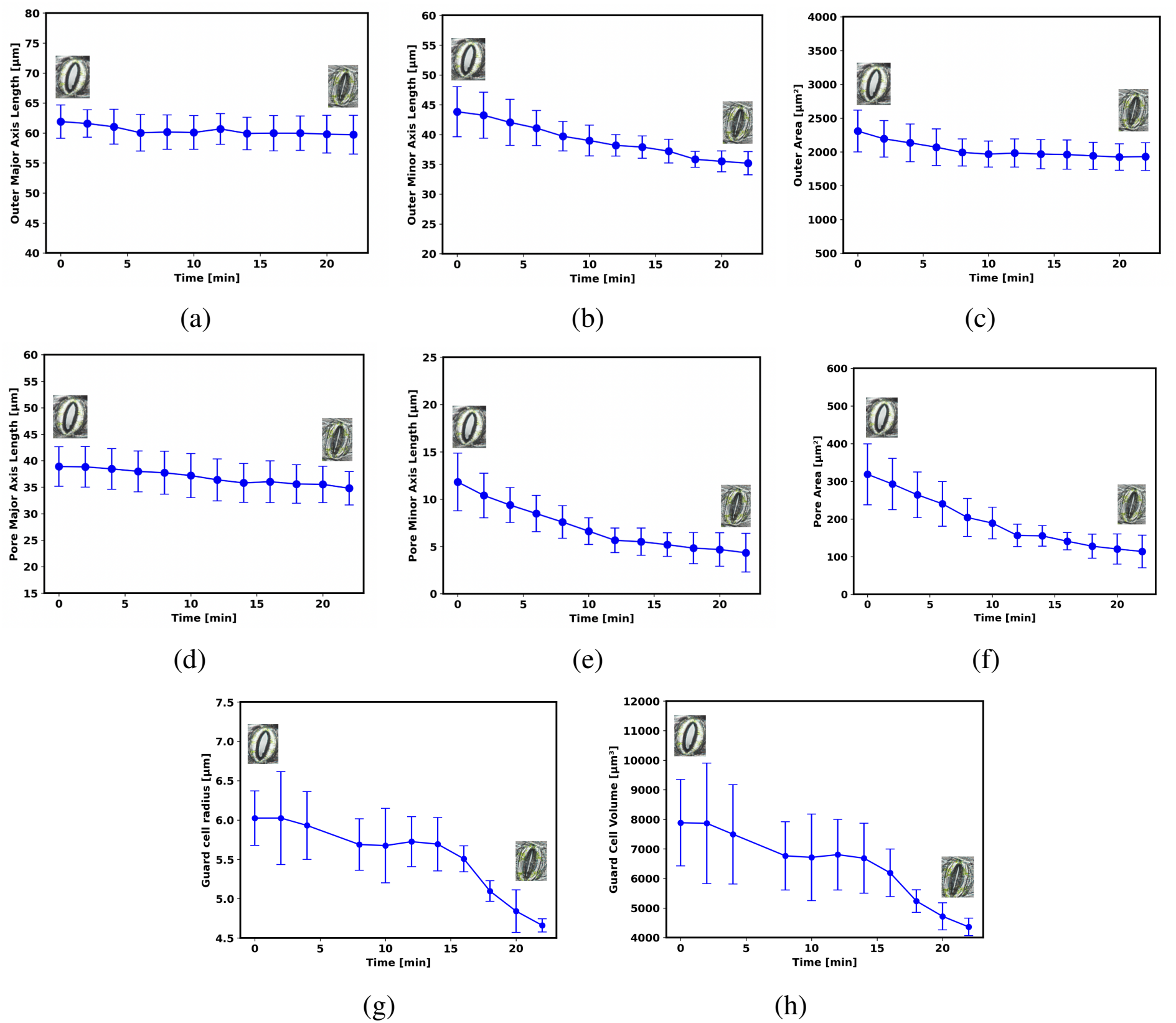
Variations observed in the *T. Zebrina* guard cell dimensions and the volume during a stomatal closing process (a) outer major axis (b) outer minor axis (c) area (d) pore major axis (e) pore minor axis or aperture, *A* (f) pore area (g) guard cell lumen radius, *ρ* and (h) guard cell volume

Differential variation in stomatal dimensions suggests anisotropic properties of the guard cells. The guard cell dimensions do not change significantly towards the end of the closing period, as demonstrated by the smaller error bars. The guard cell lumen radius (*ρ*) and volume (*πρ*^2^*L*) show a gradual decrease with some fluctuations until 14 min, after which they show a sharp decline (Figures 6g and 6h). This indicates a biphasic nature, with an initial slow phase, followed by a fast phase. The final volume decreases to almost 50% of its initial volume.

### 3.2 Guard cell mechanical properties

As the dimensions of the guard cell and pore are changing during the opening-closing process, the strain experienced by the stomata along the walls also changes. From the dimensional changes, the strain is calculated along the major and minor axes of the guard cell and the pore, respectively, using equation 2 and is shown in Figure 7 a-d. The negative values of strain indicate compressive strain experienced by the guard cell walls during the closing of stomata. The strain in the guard cell and the pore along the major and minor axes decreases while closing (Figure 7), indicating a shrinkage from the reference open state. The strain shows large error bars due to high variability in the open state reference lengths across different samples. The compressibility along the minor axis is almost 5-6 times higher than that along the major axis, indicating a much higher contraction along the minor axis direction (guard cell wall moduli along major and minor shown in Supporting information, Figure S2.).

**Figure 7:**
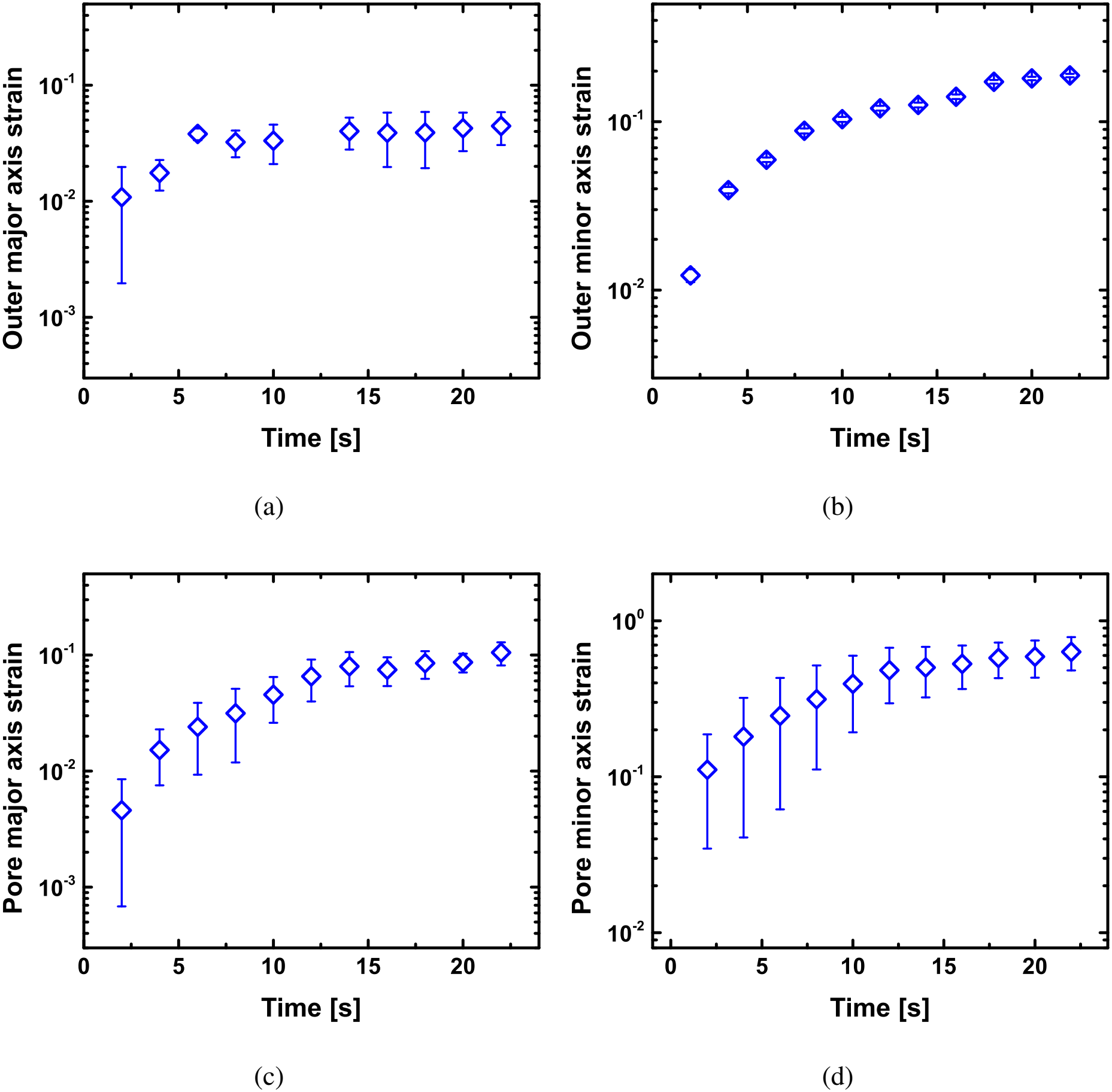
Strain experienced by guard cell wall and the pore along their major and minor axes during stomatal closing.

Using a simply supported beam assumption for the guard cell undergoing flexural deformation during closing, the flexural modulus (*E_f_*) variation of the guard cell is estimated (equation 3) and is shown in Figure 9a. Slope *m* used in equation 3 is obtained from the stomatal force (*F_g_*) vs. deflection curve (*δ* = *A/*2) shown in Figure 9b. Two values of the slope (*m*_1_ and *m*_2_) corresponding to the slow and the fast phases of closing are used in estimating the flexural modulus of the guard cell.

The guard cells exhibit two regimes of flexural modulus in the range *∼* 114 - 175 MPa. Flexural modulus of the guard cells is found to increase during the stomatal closing process. The increase in flexural modulus occurs in two distinct phases: a gradual increase followed by a rapid increase during closing. The variation in stomatal force acting on the guard cell wall is shown in Figure 8a. During the closing process, the force decreases monotonically from 960 *µN* to 353 *µN* (Figure 8a). The stomatal force variation with aperture gives a good fit to an exponential decay function (equation 6, Figure 8a). The value of the decay constant from the fit is estimated to be *k* = 0.08 min^−1^, corresponding to a time constant of *τ* = 12.5 min. This implies that the stomatal force decays to *∼*37% of its initial value in about 12.5 min. The constant, *C* = 236.7*µN*, indicates that a residual stomatal force is present in the guard cell walls even at the end of the closing process.

**Figure 8:**
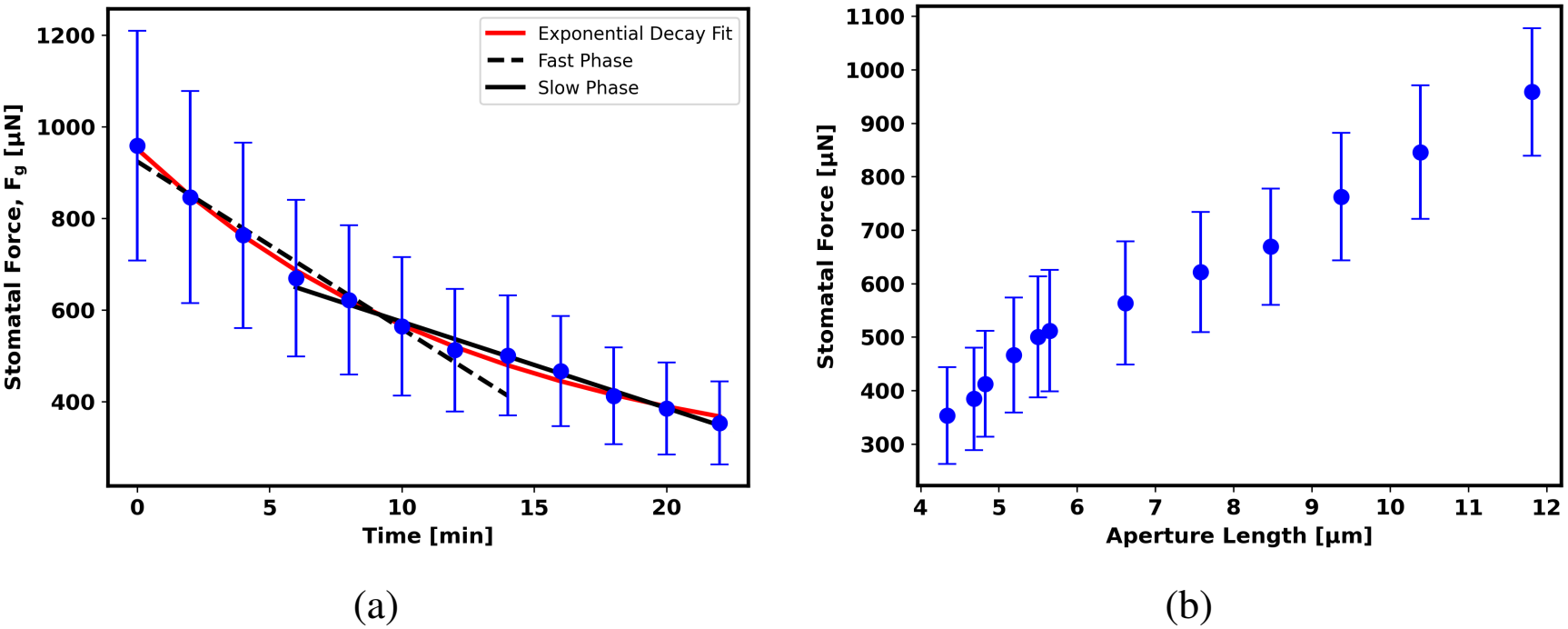
Variation in the stomatal force acting on the guard cell walls due to turgor pressure inside the guard cells for *T. Zebrina*. Turgor pressure values were obtained from [24] for *T. virginiana*. (a) Stomatal force, *F_g_* variation with stomatal closing time. Black dashed line denotes the fast decay region and black solid line denotes the slow decay region (b) Stomatal force, *F_g_* variation with Aperture length, *A*

### 3.3 Guard cell fluid properties from non-invasive microrheology measurements

There have been numerous hypotheses regarding the functioning of guard cells, which involve osmoregulatory processes within these cells. These processes are probably controlled by variations in sugar concentration [48], ion concentration [48] and pH [49]. However, there have not been any direct measurements of the physical properties of the guard cell fluid reported in the literature other than the turgor pressure. Using chloroplasts inside the guard cell as an optical trap, viscosity of the guard cell fluid of *T. Zebrina* during the stomatal closing is measured (optical trapping of the chloroplast within the guard cell is shown in Supporting information, video S1). In this microrheology experiment, the optical power spectral density (PSD) of the trap is measured in the frequency domain. To obtain the viscosity of the guard cell fluid (*µ_p_*), the PSD data were fitted using the Stokes Oldroyd-B model (equation 8). PSD data at three different aperture lengths corresponding to different stomatal closing times are shown in Figures 10a-c. Viscosity variations of the guard cell fluid (*µ_p_*), for various aperture lengths, are shown in Figure 10d. The viscosity of the guard cell fluid (*µ_p_*) is found to vary between 2 and 6 mPa.s. The viscosity of the guard cell fluid exhibits a non-monotonic variation during the stomatal closing process, initially decreasing and then increasing, as shown in Figure 10d. Most interesting observation from the microrheology experiments is a transition from “fluid-like to gel-like behaviour” of the guard cell fluid during closing of the stomata (Figure 11b). The frequency-dependent viscoelastic properties, such as the storage modulus (*G′*) and the loss modulus (*G″*), obtained at different aperture lengths are shown in Figure 11a. The general behaviour of the guard cell fluid can be described as non-Newtonian fluid-like, with strong frequency dependence for both *G′* and *G″* (*G′ ∝ ω*^2^ and *G″ ∝ ω*, below 100 rad/s). Viscoelastic fluids, such as dilute polymer solutions, exhibit this kind of response [50]. However, at higher frequencies (*>* 100 *rad/s*), *G′* values become constant and increase from 100 Pa to 600 Pa during the stomatal closing (Figure 11b). In the open state of the stomata (12.8 *µ*m), *G′ < G″* at all the frequencies, indicating more viscous fluid-like behaviour of the guard cell fluid. This also supports the viscosity of the guard cell fluid, which is relatively higher in the open state. However, in the closed state of the stomata (3.8 *µ*m), a crossover between the storage and loss modulus is observed *>* 100 *rad/s*, indicating a transition of the fluid behaviour to a more elastic nature. Interestingly, no such crossover is observed in the guard cell fluid behaviour in the open state. These observations indicate that during the opening-closing process, the guard cell fluid undergoes significant changes in its viscoelastic behaviour. Specifically, during stomatal closing, the guard cell fluid transitions from a viscoelastic fluid-like to a more viscoelastic solid-like nature.

## 4 Discussion

### 4.1 Biphasic nature of stomatal closure

Morphological changes and corresponding mechanical properties of the stomata, along with the guard cell fluid viscosity measurements using microrheology carried out on *T. Zebrina* give some novel insights into the stomatal closing process. The results are summarised in Table 1. Earlier experimental studies conducted on *V. faba* and *T. Virginiana* species during stomatal opening showed a biphasic nature in the turgor pressure and guard cell volume variation with aperture [18, 24]. However, the various mechanical models used for describing the mechanics of stomatal opening have failed to capture this biphasic nature of the guard cell opening process [33].

**Table 1:** Mechanical properties of the guard cell and the guard cell fluid during the biphasic stomatal closing.

| **Guard cell property [units]** | **Fast phase (< 12.5 min)** | **Slow phase (> 12.5 min)** |
|---|---|---|
| Aperture, *A*[*μm*] | 11.8 - 5.6 | 5.6 - 4.3 |
| Stomatal force, *F<sub>g</sub>*[*μN*] | 958.3 - 511.8 | 511.8 - 353 |
| Stiffness [N/m] | 155 | 254 |
| Flexural modulus,*E<sub>f</sub>* [MPa] | 116 - 121 | 157 - 229 |
| **Guard cell fluid property** | **open state** | **closed state** |
| Viscosity, *μ<sub>s</sub>*[m Pa.s] | 6 | 2 |
| Storage modulus, *G*′ [Pa] | 100 | 600 |

In the present study, we observed the stomata to go from the open state to the nearly closed state in approximately 22 min. A fast decrease in the aperture size (pore minor axis) and pore area is observed until 12 min, followed by a more gradual reduction, leading to the stabilization of the pore aperture and pore area (Figures 6e and 6f). This biphasic pattern suggests that stomatal closure occurs in two distinct phases: an initial fast phase, followed by a slower phase. A similar trend is also observed in the estimated stomatal force variations (Figure 8a). The stomatal force exhibits a fast drop from 958 *µN* to 511 *µN* (for about 50% closure in the stomata) in about 12.5 min, followed by a more gradual reduction from 511 *µN* to a stable 353 *µN* in the final 10 min. Linear fitting of the two phases reveals that the initial rate of decline is nearly twice as fast as the subsequent phase, further indicating a biphasic relaxation process operational during the stomatal closure (Figure 8a). The stiffness of the guard cells also shows this biphasic trend. During the initial fast phase of closing, the stiffness of the guard cell (155 N/m) is lower than the stiffness during the slow phase of closing (254 N/m) (Figure 9b).

**Figure 9:**
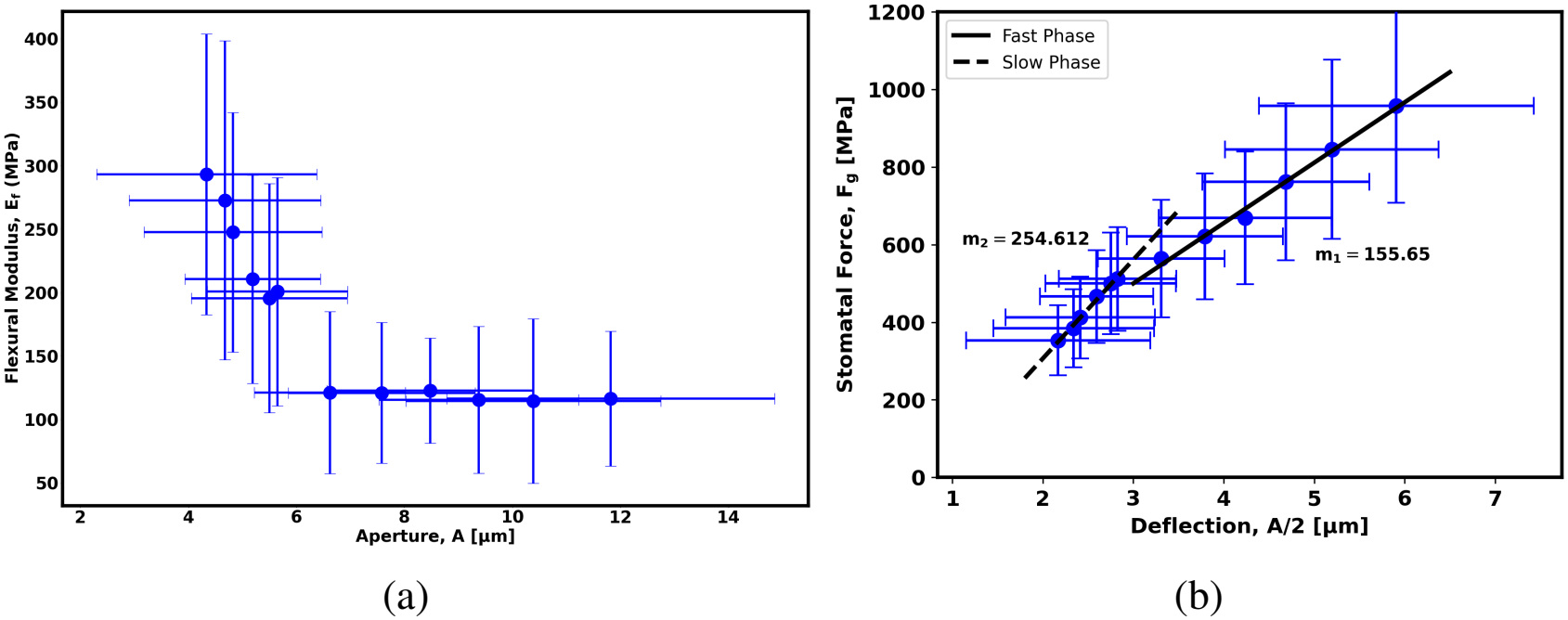
(a) Flexural modulus variations of the guard cell during the stomata closing and (b) Estimation of the slope *m* in equation 3 from stomatal force vs. deflection length

### 4.2 Viscoelasticity of the guard cell fluid

Turgor pressure during the opening process is the only quantity measured experimentally within the guard cell. For the first time, we were able to measure the viscosity of the guard cell fluid (cytoplasmic fluid) using microrheology (Figures 10 and 11a, Table 1). The obtained viscosity varies between 2 and 6 mPa.s during the stomatal closing process. An important observation from the study is the viscosity changes in the guard cell fluid with the stomatal aperture change, which also exhibits a biphasic behaviour. The guard cell fluid undergoes a transition, where it shows more elastic behaviour (*G′ > G″* at frequencies *>* 100 *rad/s*) in the closed state (aperture 3.8 *µm*) of the stomata in comparison to a more viscous nature (*G″ > G′* at all frequencies) in the open state (aperture 12.8 *µm*). Our observations indicate that stomatal closing is accompanied not only by an increase in the guard cell stiffness, but also by an increase in the guard cell fluid viscosity and elasticity. In addition, the guard cell maintaining a minimum aperture and shape at maximum closure requires an internal fluid behaviour to be viscoelastic solid-like (with a higher elasticity contribution that helps the fluid retain the shape). For example, if the guard cell fluid consists of only water and ions, the chances of such shape retention would be minimal. This indicates the guard cell fluid is viscoelastic, probably due to the presence of polysaccharides such as pectins (ruthenium red stained stomata during different stages of closing show the presence of pectin, Supporting information, Figure S1). These macromolecules can also undergo some amount of crosslinking due to calcium (*Ca*^2+^) influx during the stomatal closing. The gel-like response of the guard cell fluid may also contribute to the slow phase of closing. The gel can also retain a minimum amount of water, unlike un-crosslinked polymer chains being present in the water.

**Figure 10:**
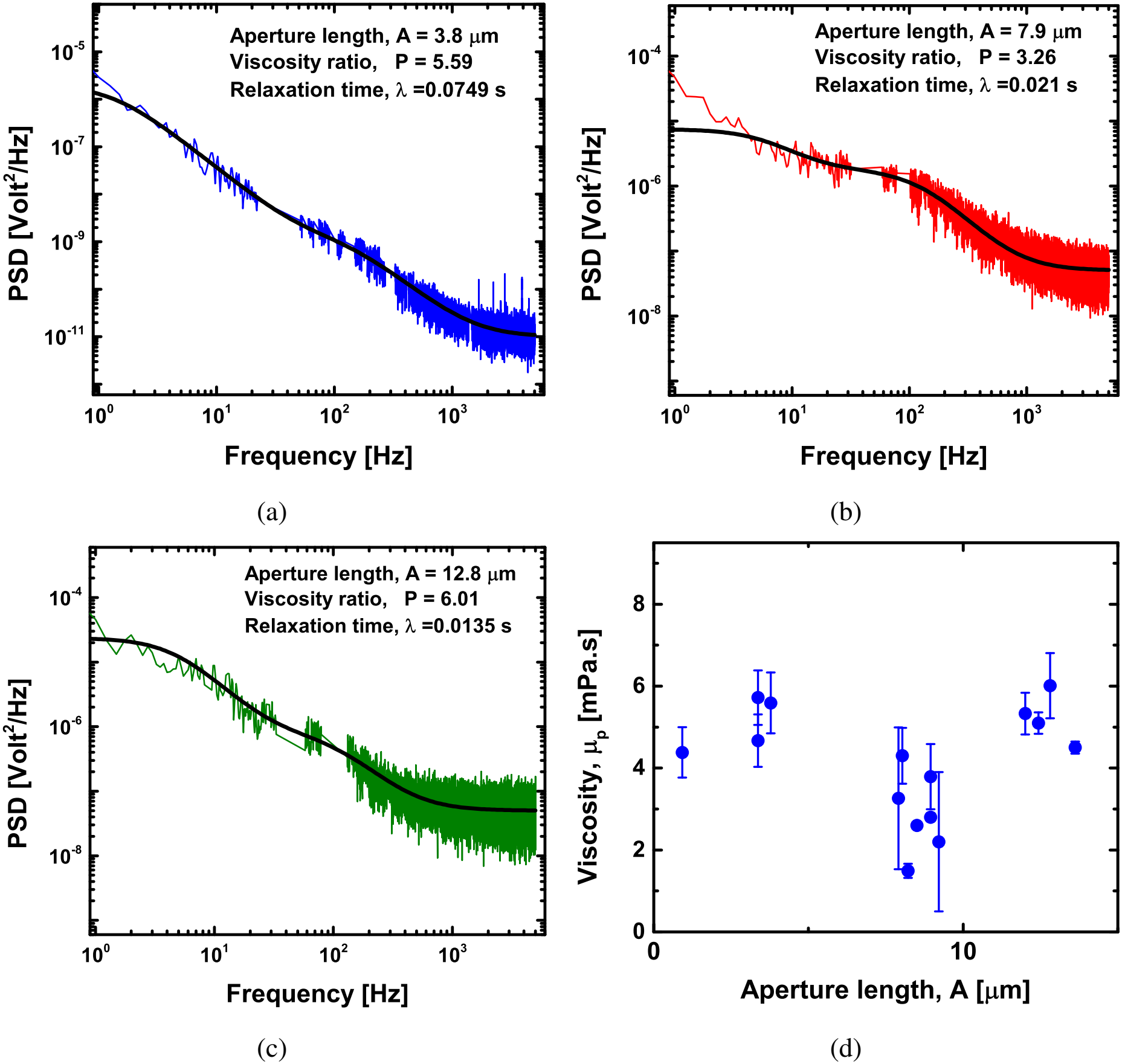
Power spectral density (PSD) of guard cell fluid at three different aperture lengths (A) (a) at 3.8 *µ*m (b) 7.8 *µ*m (c) 12.8 *µ*m during the closing of the stomata. The solid black lines represent the Oldroyd-B model fits to the data (d) Viscosity of the guard cell fluid at different stomatal aperture lengths.

**Figure 11:**
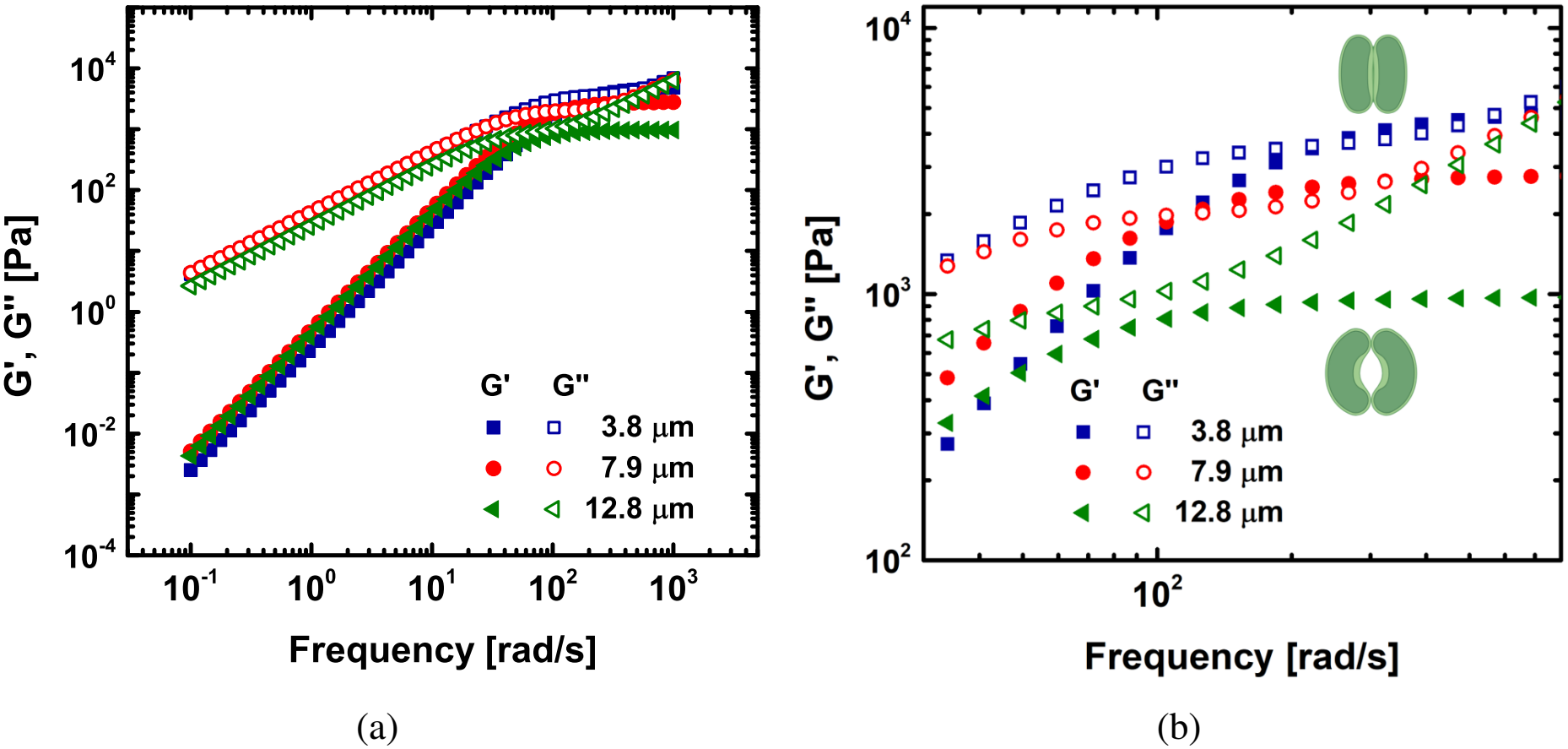
Viscoelastic response of the guard cell fluid obtained using the Stokes Oldroyd-B model fit to PSD data shown in Figure 10 (a) Storage (*G′*) and loss modulus (*G″*) variation with frequency at three selected aperture lengths (b) above 100 rad/s, *G′* crosses over the *G″* for 3.8 and 7.8 *µ*m aperture length indicating a viscoelastic solid-like (gel-like) behaviour and at for 12.8 *µ*m aperture length, *G″ > G″* indicating fluid-like behaviour

Earlier studies have shown that anion channels, such as rapid channels (R-type) and slow channels (S-type), facilitate rapid anion efflux from within the guard cells triggered by abscisic acid (ABA), leading to a loss in turgor pressure and resulting in the initial fast phase of stomatal closure [51, 15]. Stomatal closure is accompanied by an increase in the Ca^+2^ concentration within the guard cell cytoplasm [52]. The observed second or slow phase of stomatal closure has been attributed to the progressive stiffening of the guard cell walls due to Ca^2+^-induced pectin cross-linking. The biphasic dynamics observed in the pore geometry, stomatal force, guard cell stiffness and guard cell fluid behaviour indicate possible pectin-based crosslinking present in the guard cell walls as well as guard cell fluid, where a fast initial phase may reflect rapid osmoregulated changes, whereas the slower phase may involve an active role of pectin polysaccharides undergoing stiffening and reversible gel formation.

### 4.3 Maintenance of minimum stomatal aperture by baseline stomatal force and fluid elasticity

The turgor pressure inside the guard cells in the “closed state” does not go to zero, as observed in the case of *Vicia faba*, in which the turgor pressure goes from 4 MPa to 1 MPa [16, 17]. The ion efflux required for guard cell closure does not result in complete depletion of ions [13]. The retention of some K+ ions and anions helps maintain a baseline turgor level, which preserves the cell integrity and performs important physiological functions. The minimum turgor level helps with essential water and gas exchange even in the closed state [53, 54] and allows rapid reopening of the stomata in response to various stimuli [13]. From the mechanical properties estimated in the present study, it can be observed that there is a minimum stomatal force in the closed state of the stomata. The constant term *C* obtained from the negative exponential fit in Figure 8a indicates that, even at longer times when the stomatal pore is closed, there is a finite stomatal force within the guard cell walls. The steady-state or baseline stomatal force (*F_gc_*) value is found to be 236.68 *µN* for *T. zebrina*. This baseline stomatal force suggests that the guard cells remain in a pre-stressed condition to facilitate faster reopening times,. This contributes to the ability of guard cells to undergo repeated opening-closing cycles and their extreme sensitivity to environmental cues. The cross-linked pectin present in the stomatal wall and the fluid in the closed state may play a role in maintaining the baseline stomatal force as well as the baseline aperture. The three-dimensional network of calcium-crosslinked pectin shows a great ability to absorb and store water [55, 56, 57], resulting in a turgor even in the closed state. Moreover, the non-zero stomatal force along with the radially distributed cellulose microfibrils in the closed state results in the guard cell wall to remain sufficiently elastic to store mechanical energy, implying that stomatal dynamics is driven by a combination of osmotic regulations, guard cell stiffness and the guard cell fluid viscoelasticity.

## Acknowledgements

The force Spectroscopy experimental set-up used in this study was supported by the DBT/Wellcome Trust India Alliance Fellowship IA/I/20/1/504900 awarded to Basudev Roy.

## Competing Interests

None

## Author Contributions

VS and RB planned and designed the research. MRS and CS performed experiments. MRS, PS, CS, RB and SV analysed the data and wrote the manuscript. MRS and PS contributed equally.

## Notes

### Competing Interest Statement

The authors have declared no competing interest.

